# Comparative Genomic Characterisation of *Staphylococcus aureus* Bacteriophages with Reported Biofilm Outcomes

**DOI:** 10.64898/2026.12.07.771902

**Authors:** Intania Araminta Febrianti, Ivan Armadi Hasugian

**Author notes:** **How to cite**: Febrianti IA, Hasugian IA. Comparative genomic characterisation of *Staphylococcus aureus* bacteriophages with reported biofilm outcomes.

## Abstract

**BACKGROUND:** Bacteriophages are studied against *Staphylococcus aureus* biofilms, but reported outcomes come from experiments differing in isolate, biofilm stage, dose and readout.

**OBJECTIVES:** To characterise by comparative genomics 15 *S. aureus* bacteriophage genome records with published quantitative biofilm outcomes.

**METHODS:** Deposited, Pharokka and Phold product names were processed separately through one detection funnel; domains came from InterProScan 6 profile matches; relatedness was measured by VIRIDIC and a large terminase subunit (TerL) phylogeny.

**FINDINGS:** Genome sizes were 17,450–148,511 bp and GC content 29.14–30.46%. Endolysin and holin candidates were detected in all 15 records, tail fibre/receptor-binding protein (RBP) candidates in 13. An intron-split *lysK* made the selected endolysin one moiety in seven records; endolysin candidates showed seven domain architectures, whereas the 13 RBP candidates shared one two-domain architecture but ranged from 52.8% to 100.0% in pairwise identity. Changing the annotation source raised the holin call from 10 to 15 and the RBP call from 10 to 13 of 15 records, without changing the genomes. VIRIDIC resolved nine species and three genus clusters; the TerL phylogeny one split.

**MAIN CONCLUSIONS:** Reported biofilm changes varied by isolate, condition and outcome measure; the genomic comparisons are descriptive and did not predict biofilm response.

## INTRODUCTION

*Staphylococcus aureus* is an opportunistic pathogen that causes infections ranging from skin and soft-tissue infections to bacteraemia and endocarditis. The treatment of methicillin-resistant *S. aureus* (MRSA) is further complicated when bacteria grow in biofilms. In these communities, cells are embedded in an extracellular matrix containing polysaccharides, proteins and extracellular DNA. Biofilm-associated persistence poses a challenge distinct from antibiotic resistance: susceptibility measured in planktonic culture does not necessarily describe how bacteria respond to treatment within a biofilm .^(1-3)^

Bacteriophages have been investigated both for their ability to inhibit biofilm formation and for their effects on established biofilms. These are distinct experimental questions. A reduction in attached biomass during biofilm formation does not establish that the same phage can reduce biomass in a preformed biofilm. For example, Suchithra et al.^(4)^ evaluated RuSa1 in separate assays for biofilm formation and for disruption of established biofilms. Vandersteegen et al.^(5)^ measured residual attached biomass after treating established *S. aureus* biofilms separately with Romulus, Remus and ISP. Such results describe responses under the conditions tested and do not establish a ranking that can be generalised across bacterial isolates or assays. A previous narrative review likewise found that activity against biofilms was strain- and phage-specific, with some phages reducing biomass and others increasing it .^(6)^ Increases in attached biomass under phage exposure have been reported through unrelated mechanisms: in *S. aureus*, low-level predation by phiIPLA-RODI increased adhered biomass through accumulation of extracellular DNA,^(7)^ and the effect depended on the strain and the environmental pH ;^(8)^ in other genera, biofilm increases have followed phage-mediated lysis that releases extracellular DNA (*Shewanella oneidensis*),^(9)^ the incorporation of filamentous phage particles into the matrix (*Pseudomonas aeruginosa*)^(10)^ and selection for mucoid variants during coevolution (*Pseudomonas fluorescens*).^(11)^ A broader analysis of biofilm formation under phage predation reached a similar conclusion .^(12)^

The outcome measure also determines what can be inferred from an experiment. Crystal violet staining estimates total attached biomass and does not distinguish viable cells from other material retained on the surface. Viable counts instead quantify culturable cells recovered from the biofilm. Lerdsittikul et al.^(3)^ reported significant reductions in both attached biomass and viable counts after VL10 treatment under some exposure conditions, whereas neither outcome changed significantly under another condition. Rodríguez-Pinilla et al.^(13)^ reported that INT105 significantly reduced viable counts in two *S. aureus* strains, but a significant reduction in attached biomass was detected in only one of them. These findings illustrate why published responses should be interpreted by bacterial isolate, experimental condition and outcome measure rather than assigned a single label for each phage. Comparative genomics complements these observations by describing genomic relatedness and by identifying annotated features that can be compared across phages without isolating new phages .^(14)^ Host-side determinants of phage host range have also been examined across *S. aureus* genomes .^(15)^ An annotation, however, is not experimental evidence of protein activity, and a domain match alone does not establish a protein’s biological role. Rodríguez-Pinilla *et al*.^*(13)*^, for example, reported a CHAP domain in two INT105 proteins assigned different putative roles: a tail-tip lysin and an endolysin. Comparing phages therefore requires attention to both the feature reported and the evidence behind its assignment. The lysis cassette of a staphylococcal phage comprises a holin, which permeabilises the cytoplasmic membrane at the end of infection, and an endolysin, which degrades the peptidoglycan; in the LysK-type endolysins of these phages the enzyme is built from an N-terminal CHAP domain, a central amidase-2 domain and a C-terminal SH3b cell-wall-binding domain, an architecture we measured across 22 *S. aureus* phage genomes in the previous study.^(16)^ Proteins that mediate first contact with the host surface, such as tail fibres, tailspikes and baseplate-associated proteins, are the main structural candidates for host recognition, and engineering of their binding regions can change host range without changing the lytic enzymes .^(17-18)^ Here, a tail fibre/RBP candidate denotes a CDS whose product name matched predefined terms, and InterPro support for each candidate was recorded separately. The computational framework applied here was established in our previous in silico study of *S. aureus* phage genomes .^(16)^ Applying it to phages identified from published biofilm studies allows their genomic features to be compared on a consistent basis, even when the original studies used different biofilm assays.

The present study aimed to characterise a literature-derived panel of *S. aureus* bacteriophages with published quantitative biofilm outcomes. Phage identities were established from the primary literature and subsequently matched to versioned genome records. We applied the code and annotation framework established in our previous in silico study to compare genomic characteristics, annotated lysis and host-recognition features, and intergenomic relatedness .^(16)^ Published biofilm outcomes were used to contextualise the genomic comparisons, with attached biomass and viable counts interpreted separately. The analysis was descriptive and was not designed to validate genomic predictors of biofilm response.

## MATERIALS AND METHODS

### 2.1 Study design and panel assembly

This exploratory comparative genomic study used published quantitative biofilm outcomes to identify *S. aureus* phages for genomic comparison. Phage identities reported in the primary studies were matched to versioned genome records. The genomic analysis used an updated version of the computational pipeline, data-processing structure and annotation framework established in our previous in silico study of 22 *S. aureus* phage genomes.^(16)^ Published biofilm outcomes were used to contextualise the genomic comparisons. Genome records were retrieved from NCBI between 18 and 21 November 2026. Thirteen of the 15 records were not part of the panel of our previous study; two records, vB_SauM-515A1 (MN047438.1) and vB_SauP-436A1 (MN150710.1, reported as vB_SauP-436A in the biofilm study), were retained from that panel as comparators with contrasting published biomass responses. The analysis metadata classified MN047438.1 as draft or partial; the record was retained to link the present comparisons to the published biofilm and genomic observations.

### 2.2 Search strategy

Candidate articles on bacteriophages and *Staphylococcus aureus* biofilms were identified between 18 and 21 November 2026 using an AI-assisted search. Claude (Anthropic) was used to suggest potentially relevant articles. The first author examined the primary articles and applied the eligibility criteria in Section 2.3. Inclusion decisions were based on the primary articles, not on AI-generated summaries.

### 2.3 Eligibility criteria

Studies were eligible for the primary synthesis if they (i) investigated *S. aureus* isolates; (ii) exposed established biofilms or biofilm-forming cultures to a named lytic phage; (iii) reported a quantitative biofilm outcome, such as attached biomass or viable cell counts, relative to an untreated control; and (iv) reported outcomes attributable to a single phage. Microscopy was eligible as an outcome measure when it provided a quantitative measure of attached biomass or viable cells; qualitative images alone were not sufficient for inclusion. Studies of phage mixtures or phage–antibiotic combinations were eligible only if a single-phage arm with an appropriate untreated control could be extracted separately. Combination-only outcomes, studies of purified endolysins or depolymerases alone, and prophage studies in other bacterial species were excluded from the primary synthesis; relevant findings could be discussed separately as contextual evidence. Records for which the full text could not be obtained were excluded from the primary synthesis. Eligibility as biofilm evidence was assessed separately from eligibility for the genomic panel. A study could meet the biofilm criteria even if the reported phage identity could not be matched to a versioned genome record. Unresolved identity matches were flagged separately from the genomic results.

### 2.4 Data extraction and coding

The first author extracted and coded data from the primary articles under the methodological guidance of the second author. Extracted fields included the phage name as reported, bacterial isolate, biofilm stage, exposure conditions, comparator, outcome measures and statistical methods, where available. Outcomes were recorded separately by phage, isolate, experimental condition and outcome measure. Attached biomass and viable counts were coded separately, and the direction of change was recorded separately from statistical significance. Where the source allowed, outcomes that were not assessed were distinguished from outcomes that were assessed but not reported; neither was treated as a non-significant result. The accession cited in the primary article, where available, was recorded separately from the versioned accession used for genomic analysis.

### 2.5 Genome annotation and whole-genome comparison

The genomic analyses were performed with version V.5.2 of the computational pipeline, developed from release v3.2.3, which was used in our previous study .^(16,19)^ Stages S1–S7 were used: genome statistics and taxonomy (S1), holin and tail fibre or receptor-binding protein detection (S2), TerL extraction (S3), endolysin candidates (S4), RBP candidate extraction and domain audit (S5), de novo tRNA prediction (S6) and codon-usage coverage (S7). S1–S7 were run on 6 December 2026 at engine commit 5635ec0 (code fingerprint b57b96194b43) and repeated on 7 December 2026; the values reported here are those of the 7 December run, and comprise the outputs of S1, S2, S3, S4 and S5 together with the deposited and de novo tRNA counts from S6. The 7 December run recorded no code fingerprint of its own; its output files are identical to those of 6 December except for the run time written into the three stage manifests and the order in which the InterPro domain list of one endolysin was written, neither of which changes a reported value. Stages S8–S10 (host defensome profiling, phage anti-defence analysis and CRISPR-targeting analysis) were not used in this study. The 15 records analysed here are a declared subset of a larger host arm of the same pipeline and were not processed as an independent dataset. The first author applied the workflow to the J3 dataset under the supervision of the second author, who developed the pipeline. The exact release used for the reported analyses is identified in the Data Availability statement.

Genome records were parsed with Biopython .^(20)^ Annotation followed the four-source input contract of the pipeline: the deposited record was combined with Pharokka v1.10.1 gene calling ^(21)^ and Phold v1.3.0 functional assignment,^(22)^ and each CDS took its product name from the highest-precedence source that gave an informative name. The deposited records of vB_SauM-A, -C and -D contained no CDS features. Of the 2,834 coding sequences reported across the panel, 1,577 received an informative product name (Phold 1,461; deposited record 116; Pharokka 0) and the remaining 1,257 were named “hypothetical protein” in every source; gene calling and product naming were therefore recorded separately. Residual proteins still annotated as hypothetical after Phold were passed to Phynteny, which returns a functional category rather than a product name and was therefore not used to make module calls; its output is reported as the residual annotation it resolves. To test whether module detection reflects genomic content or annotation completeness, the three product-name sources were also processed separately through the identical detection funnel, so that the annotation layer was the only variable (Table IV). Every negative call carries a reason code, and no call is reported as a genuine biological absence. The detection vocabulary is part of the deposited host profile and is not reproduced here: five holin terms, 12 tail fibre or receptor-binding protein terms, 14 broad lysis terms used as a collection net, and an 18-term denylist of matches confirmed not to be endolysins. Genome metadata and annotation outputs were summarised for each versioned record. Coding sequence counts from the pipeline summary were reported separately from CDS features in the deposited records. Holin and tail fibre or receptor-binding protein calls were treated as annotation-based detections rather than experimental evidence of protein function. Transfer RNA genes were additionally predicted de novo with tRNAscan-SE ^(23)^ and are reported separately from the tRNA features of the deposited records; no calibration level is claimed for the codon-usage axis on this subset, because the pipeline’s calibration anchor is not among the 15 records. Pairwise intergenomic similarity, aligned genome fractions and genome length ratios were summarised using VIRIDIC ^(24)^ with the default BLASTN parameters and the ICTV demarcation thresholds used in the previous study (95% for species, 70% for genus). These outputs were used to describe genomic relatedness, not to establish formal taxonomic assignments.

InterPro and VIRIDIC were both used in the previous in silico study and were retained in the present analysis. InterPro searches were submitted on 2 December 2026 and repeated on 7 December 2026; the two submissions returned the same set of matches, with the same start and end coordinates and the same scores; the output files differ in the run date recorded in them and, for the endolysin set, in the order in which the rows were written. VIRIDIC was run on 25 November 2026 as the stand-alone command-line version (repository commit d7db803, 19 October 2023) in a Docker container, with BLAST+ blastn 2.17.0+; the run was repeated on 2 December 2026 from an empty output directory, its BLASTN log was empty, and the repeat returned the same similarity matrix and the same cluster assignment. Protein-level audit tables were used to distinguish InterPro annotations recorded directly for a candidate protein from evidence linked through an identical sequence: submissions were deduplicated by sequence, so a verdict was joined to every copy of a protein by its sequence digest rather than by accession. For interrupted loci, the annotation of an individual fragment was distinguished from the curated interpretation of the full locus, and the tabulated length and domain content are those of the moiety that the extractor selected, with the architecture of the intact enzyme given in the footnotes to Table III. Missing annotations and unexamined candidates were not treated as evidence of domain absence. Pairwise amino-acid identity across the 13 tail fibre or receptor-binding protein candidates was measured separately, so that any statement about their similarity rests on a measurement rather than on the presence of a shared domain. The 13 sequences were aligned with MAFFT v7.526 using the L-INS-i strategy, identity was counted over the positions at which both sequences carry a residue, and the count was repeated over the alignment columns spanned by each of the two domains. Domain assignments were interpreted as annotation evidence, not as experimental confirmation of protein function .^(25)^

### 2.6 Large terminase subunit phylogeny

TerL is a conserved marker for comparing tailed phages .^(26)^ Sequences were extracted by pipeline stage S3 from the unified annotation of each record, taking the longest terminase-annotated coding sequence where more than one was present .^(16)^ Sequences were recovered for 13 of the 15 records; none was extracted for MN150710.1 (18,028 bp) and PZ019817.1 (17,450 bp). The 13 sequences (217–605 aa) were aligned with MAFFT using the L-INS-i strategy in a local run of MAFFT v7.526 on 7 December 2026 .^(27)^ A maximum-likelihood tree was inferred with IQ-TREE 3.1.4 ^(28)^ from the 608-column alignment without trimming, using ModelFinder,^(29)^ which selected Q.YEAST by the Bayesian information criterion, and 1,000 ultrafast bootstrap replicates ^(30)^ with 1,000 SH-aLRT replicates.

### 2.7 Figure preparation

Figure 1 was drawn in IBS 2.0 ^(31)^ from the InterProScan 6 residue coordinates of the selected endolysin and tail fibre or receptor-binding protein candidates, restricted to profile matches. Figure 2 is the heatmap written by VIRIDIC itself in the run described in section 2.5; it was not redrawn. Figure 3 was drawn with the iTOL web server,^(32)^ accessed on 13 December 2026, from the IQ-TREE Newick file, with five tip-level annotation layers generated from Tables II, III and IV: VIRIDIC genus cluster, endolysin domain architecture, whether *lysK* is interrupted by a group I intron, the tail fibre or receptor-binding protein call in the deposited annotation and after re-annotation, and genome size. Family is not shown as a layer because all 13 records in the tree belong to the same subfamily. The iTOL annotation files and the domain coordinate table are deposited with the analysis code.

**Figure 1.**
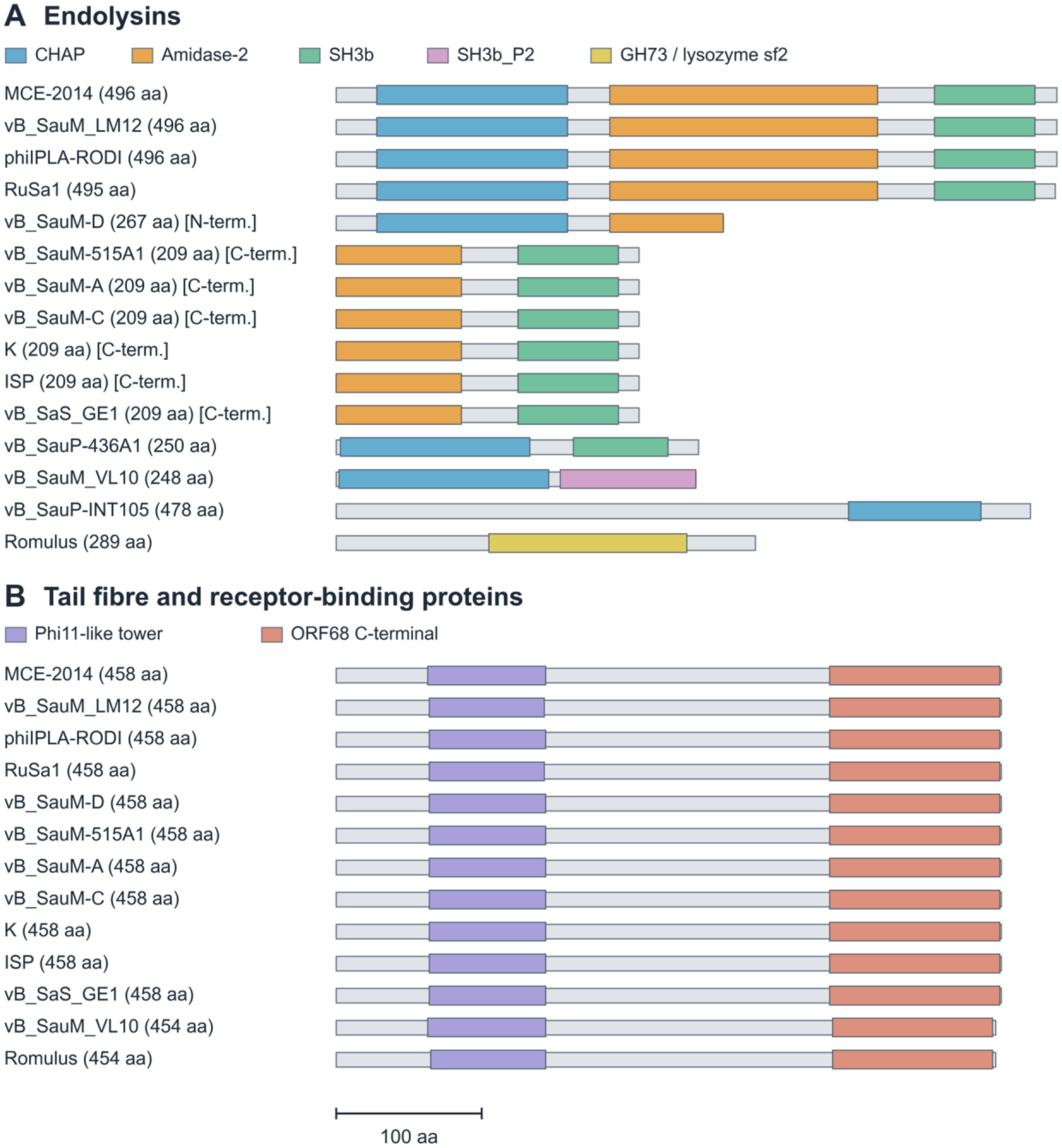
Domain architecture of the endolysin and tail fibre or receptor-binding protein candidates. (A) The endolysin candidate selected by the pipeline for each of the 15 genome records. (B) The tail fibre or receptor-binding protein candidate carrying the Phi11-like tower domain in each of the 13 records with a detection; no candidate in this category was detected in vB_SauP-436A1 or vB_SauP-INT105. Bars are drawn to scale over the protein length (209–496 aa) and domain boxes are placed at their InterProScan 6 residue coordinates. The figure shows 58 domain assignments, all of them profile matches (Pfam, 29; CATH-Gene3D, 11; SMART, 11; PROSITE profiles, 7); InterPro-N neural predictions were excluded because their score is a probability rather than an E-value. The domain families drawn are CHAP (8 proteins), amidase-2 (11), SH3b (11), SH3b_P2 (1), GH73 and lysozyme subfamily 2 (1), the Phi11-like receptor-binding tower (13) and the ORF68 C-terminal domain (13). For the seven records in which *lysK* is interrupted by a group I intron the selected candidate is the 209-aa amidase-2–SH3b moiety, except in vB_SauM-D where it is the 267-aa CHAP–amidase-2 moiety; the two moieties are marked N-terminal and C-terminal (Table III). The figure was drawn in IBS 2.0.

**Figure 2.**
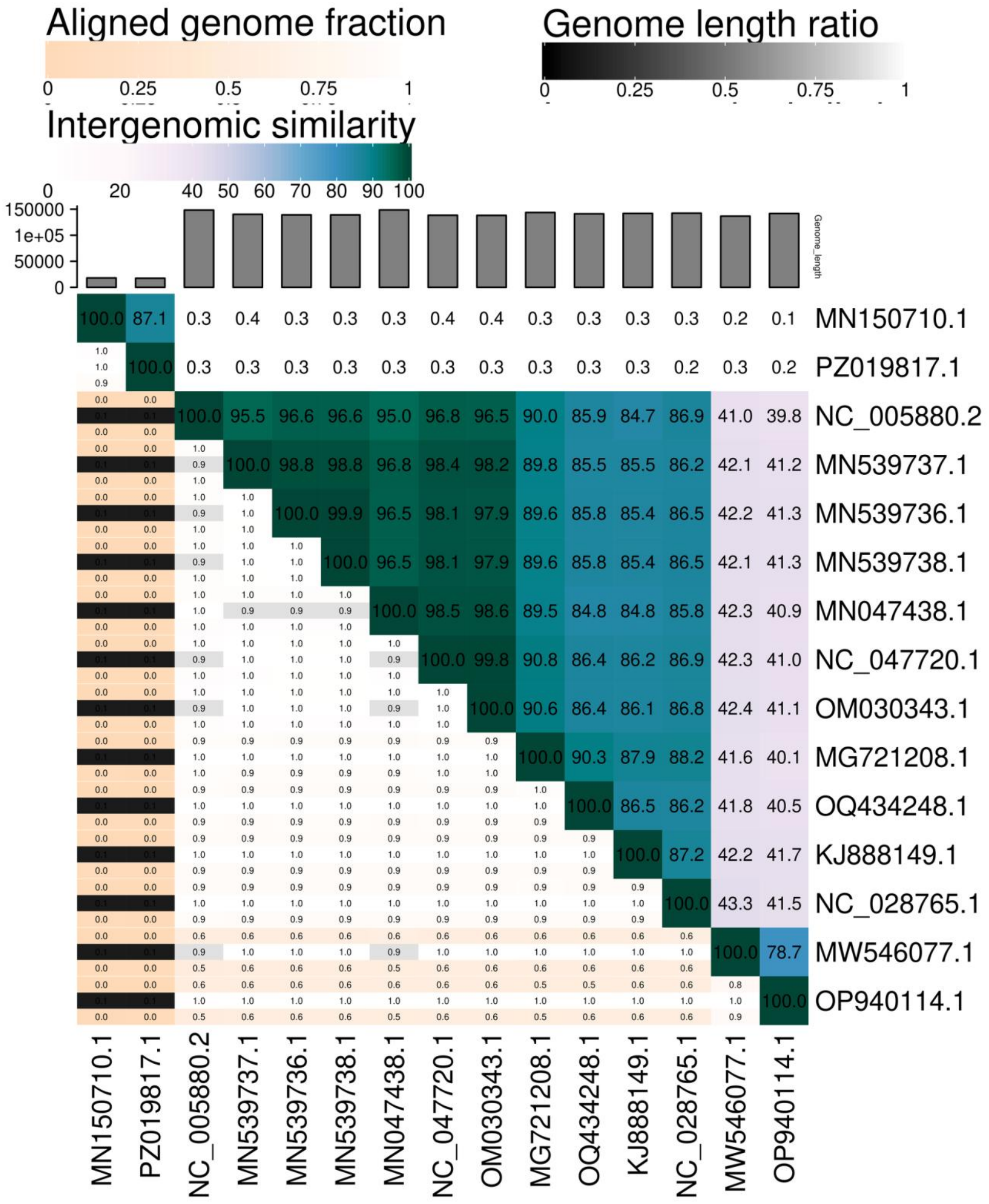
VIRIDIC heatmap for the 15 bacteriophage genome records. The upper triangle shows pairwise intergenomic similarity (%). The lower triangle displays aligned genome fractions and genome length ratios. Versioned accessions correspond to Table II.

**Figure 3.**
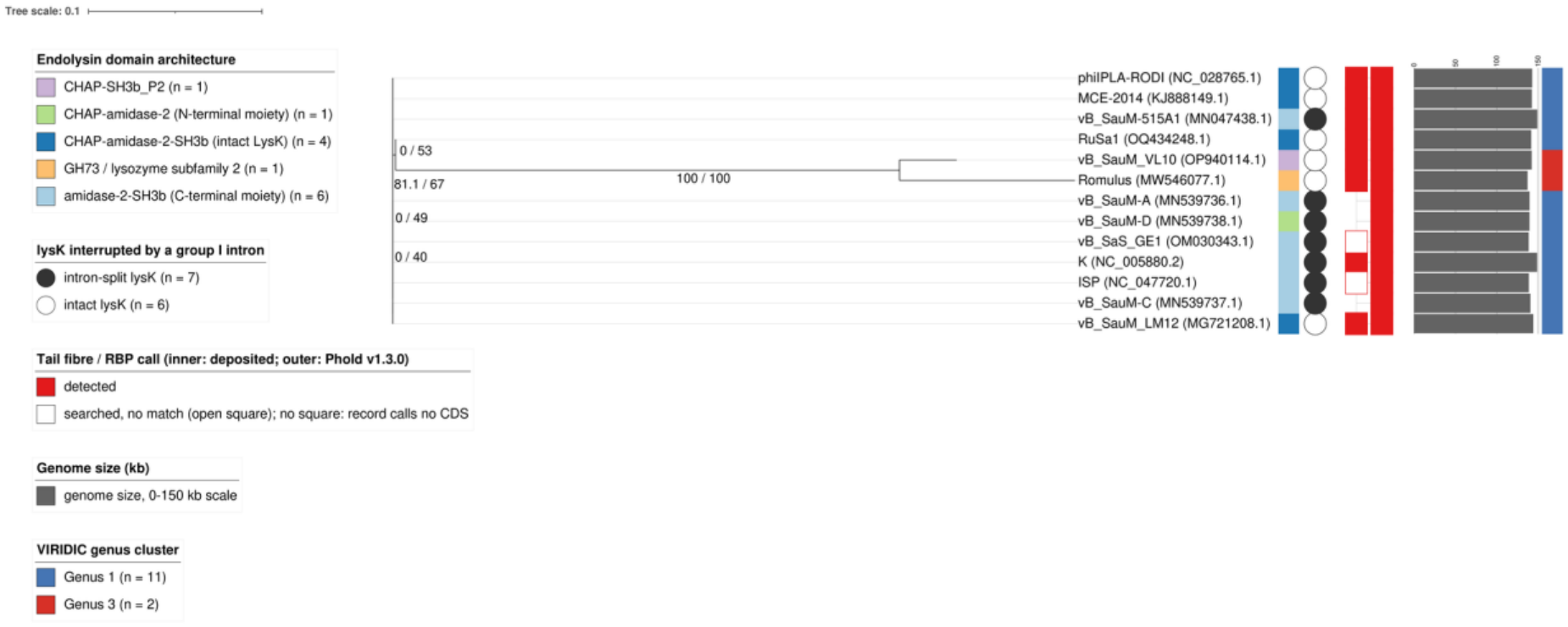
Maximum-likelihood phylogeny of the large terminase subunit (TerL) from 13 of the 15 analysed bacteriophage genome records; no TerL sequence was extracted for MN150710.1 or PZ019817.1. The 13 sequences were aligned with MAFFT v7.526 using the L-INS-i strategy, and the tree was inferred from the 608-column alignment without trimming in IQ-TREE 3.1.4 under model Q.YEAST, selected by ModelFinder under the Bayesian information criterion, with 1,000 ultrafast bootstrap and 1,000 SH-aLRT replicates. Node labels give SH-aLRT support (%) and ultrafast bootstrap support (%). Only one split is supported by both criteria: the Romulus–vB_SauM_VL10 pair (100/100), on a branch of 0.291 substitutions per site. A split grouping RuSa1 with that pair received 81.1/67 on a branch of 0.0017 substitutions per site; the three remaining internal branches have lengths of 1 × 10^−6^ substitutions per site or less and support values of 0/40, 0/49 and 0/53, and are therefore not resolved. The analysis used no outgroup, so the tree is unrooted and the position shown at the left of the figure is a display convention rather than an inferred root. The extracted TerL sequences differ in length (217–605 aa); the vB_SauM_VL10 sequence is a 217-aa fragment and the Romulus sequence a 373-aa fragment, so the branch separating that pair from the remaining records rests on a shorter aligned region than the other splits. Five tip-level layers are shown, from the tips outwards: VIRIDIC genus cluster; endolysin domain architecture; whether *lysK* is interrupted by a group I intron; the tail fibre or receptor-binding protein call in the deposited annotation and after re-annotation with Phold v1.3.0, where a filled square is a detection, an open square is a search that matched nothing and no square means the record calls no coding sequence; and genome size. All 13 records are *Herelleviridae*, subfamily *Twortvirinae*, so family is not shown as a layer. The scale bar is in amino acid substitutions per site. The tree was drawn with the iTOL web server on 13 December 2026.

### 2.8 Ethics

This study is entirely computational and analysed only publicly available genome sequences; no ethics approval was required and no biological material was accessed.

## RESULTS

### 3.1 Panel composition and published biofilm outcomes

The analysed panel comprised 15 unique phages represented by 16 study–phage entries in Table I. ISP was listed twice because it was evaluated in two studies. The published experiments were not performed under a common protocol. They differed in the isolates tested, in biofilm stage from a formation assay to a seven-day mature biofilm, in dose from 10 PFU per well to 10^9^ PFU per peg, and in readout: crystal violet absorbance was measured at five different wavelengths across the studies (570, 585, 590, 595 and 600 nm), and several studies reported viable counts instead of, or in addition to, attached biomass. Fourteen of the 16 entries recorded a decrease in at least one outcome measure, one recorded an increase in attached biomass (vB_SauM-515A1) and one was condition-dependent, increasing under low-level predation in glucose-supplemented medium and decreasing in plain medium (phiIPLA-RODI). The reported directions of change therefore describe the conditions listed in Table I rather than fixed properties of individual phages, and they are not comparable between rows. Direction is reported only in Table I, alongside the isolate, model, exposure and readout that produced it; it is not repeated in Tables II to IV, because placing a published outcome next to a genomic feature would invite a reading of association that this design cannot support.

**TABLE I.** Published quantitative biofilm outcomes for the 15 phages in the panel, by study and experimental condition.

| Phage | Accession | Study | Isolate(s), biofilm model, exposure and readout | Reported outcome | Direction |
|---|---|---|---|---|---|
| MCE-2014 [a] | KJ888149.1 | Alves et al.<sup>(33)</sup> (as DRA88) | 15981, MRSA252, H325. Established biofilm (48-h growth); phage MOI 10 in PBS; up to 48 h; CV (OD590, normalised to untreated); PBS | Normalised biomass after 48 h at MOI 10: 0.11 (15981), 0.18 (MRSA252), 0.29 (H325); phage treatment reduced biomass relative to untreated controls (P < 0.05) | Decrease |
| K [b] | NC_005880.2 | Alves et al.<sup>(33)</sup> | 15981, MRSA252, H325. As above | Normalised biomass after 48 h at MOI 10: 0.63 (15981), 0.30 (MRSA252), 0.27 (H325) | Decrease |
| vB_SauM_LM12 [c] | MG721208.1 | Melo et al.<sup>(34)</sup> | Sa12. 24-h biofilm; MOI 1; up to 24 h; Viable counts (CFU); SM buffer control | Viable cells decreased by about 1 log at 6 h; counts increased again at 24 h | Decrease, then regrowth |
| vB_SauM-515A1 [d] | MN047438.1 | Abdraimova et al.<sup>(35)</sup> | 14 sensitive isolates (of 20 clinical isolates). Mature 24-h biofilm; ≈108 PFU/mL (MOI ≈ 1); 24 h; TSB + 1% glucose; CV (OD570); PBS | Biomass increased in 9/14 isolates (64.3%); no significant effect in 5/14; no significant reduction | Increase (isolate-dependent) |
| vB_SauP-436A1 [e] | MN150710.1 | Abdraimova et al.<sup>(35)</sup> | 10 sensitive isolates. As above | Biomass decreased in 4/10 isolates (40%); no significant effect in 6/10 | Decrease (subset of isolates) |
| vB_SauM-A [f] | MN539736.1 | Kaźmierczak et al.<sup>(36)</sup> | 11 MDRSA clinical strains. 24-h biofilm; 103, 106 and 109 PFU/mL; 24 h; CFU and CV (OD570); untreated control | CFU reduced by 2–3 log in most strains; CV biomass significantly reduced, independent of titre | Decrease |
| vB_SauM-C [g] | MN539737.1 | Kaźmierczak et al.<sup>(36)</sup> | 6 of the 11 strains (phage C lysed 6/11). As above | CFU reductions of 3 and 2 log reported in 3 of 6 strains; CV biomass reduced, independent of titre | Decrease |
| vB_SauM-D [h] | MN539738.1 | Kaźmierczak et al.<sup>(36)</sup> | 11 MDRSA clinical strains. As above | CFU reduced by 2–3 log in most strains (maximum 4.14 log, strain 70); CV biomass reduced, independent of titre | Decrease |
| Romulus [i] | MW546077.1 | Vandersteegen et al.<sup>(5)</sup> | PS47. 24-h pre-grown biofilm on MBEC pegs; 107–109 phages/peg; 24 h (2–6 h: no substantial degradation); CV (A600), relative to phage-buffer control | Biomass reduced by 34.4% at 109 phages/peg; significant only at 109 | Decrease |
| ISP | NC_047720.1 | Vandersteegen et al.<sup>(5)</sup> | PS47. As above | Biomass reduced by 37.8% at 109 phages/peg; significant only at 109 | Decrease |
| ISP [j] | NC_047720.1 | Verheul et al.<sup>(37)</sup> | MRSA LUH14616; MSSA LUH15393, LUH15394, LUH15395. Immature (24-h) and mature (7-day) biofilms on Ti–Al–Nb discs; 105–108 PFU/mL (MOI 0.01–10 immature; 0.001–1 mature); 24 h; Viable counts (CFU) after sonication; untreated (BHI) control | Immature: MRSA −0.9 log; MSSA no change. Mature: MRSA −0.8 log; MSSA −0.4, −0.6, −0.2 log. Bacteria attached for 1 h increased 1.1–2.2 log during 24 h despite ISP (still 1.6–2.3 log below untreated). Persister-enriched mature biofilm: no reduction; persister population increased 3.5 log | Small decrease; limited efficacy |
| phiIPLA-RODI [k] | NC_028765.1 | Fernández et al.<sup>(8)</sup> | IPLA1; increase also in IPLA15 and Newman; no increase in RN450 and ISP479r. Biofilm formation under low-level phage (10 PFU/well) in glucose-supplemented TSB (TSBG, final pH approximately 4.75) vs plain TSB (TSB-7, initial pH approximately 7, no added glucose); preformed biofilm with 10^9 PFU/well with or without DNase; CV biomass; untreated control | Biomass increased under low-level predation in glucose medium; biomass decreased in TSB pH 7; in TSB pH 6 the increase required 104 PFU/well; DNase prevented the increase in preformed biofilm exposed to the high dose | Condition-dependent (increase or decrease) |
| vB_SaS_GE1 [l] | OM030343.1 | Grdzelishvili et al.<sup>(38)</sup> | MRSA 643 (susceptible) and 8497 (weakly susceptible), grown alone. 24-h biofilm; MOI 0.1 (3-5 x 10^6 PFU/mL); 18-24 h per the Methods, 16 h per the Fig. 6 legend; CV (OD570) and viable counts; sterile broth control | 643 alone: viable counts −1 log; OD reported unchanged in the text (the abstract states increased matrix). 8497 alone: no change in OD or counts | Viable counts decreased; biomass unclear |
| vB_SauM_VL10 [m] | OP940114.1 | Lerdsittikul et al.<sup>(3)</sup> | MRSA ATCC 43300. 48-h biofilm; 107, 108 and 109 PFU/mL; 24 h; CV (OD595) and viable counts; untreated control | Biomass −29.3% (108) and −73.3% (109); 107 not significant. Viable cells −2 log (108) and −3.2 log (109); 107 not significant | Decrease (dose-dependent) |
| RuSa1 [n] | OQ434248.1 | Suchithra et al.<sup>(4)</sup> | ATCC BAA-44. Biofilm formation assay (MOI 10, 1 and 0.1; 24 h) and established 18-h biofilm (10^4-10^8 PFU/mL; 6 h); CV (OD585), with fluorescence microscopy; plain phage buffer | Formation inhibited (>88% at MOI 10 and 1); established biofilm disrupted by 76% (10^8), 25% (10^7) and 13% (10^6 PFU/mL) | Decrease |
| vB_SauP-INT105 [o] | PZ019817.1 | Rodríguez-Pinilla et al.<sup>(13)</sup> | Sa105 and Sa296. 24-h biofilm; 108 PFU/mL; 24 h; CV (A595) and viable counts; PBS | Biomass lower in both strains, significant only in Sa296; viable counts reduced by ≈1.5 log in both strains | Decrease (viable counts in both strains; biomass in one of two) |

Notes: Direction summarises the outcome reported by the original authors for the condition listed; it is not a ranking of phages and not a measure of genomic effect. Phage names and accessions follow Table II. Arms in which the single-phage response could not be separated from mixtures or combinations were not extracted. a: MCE-2014, Alves et al., 2014 (as DRA88) – Same accession as DRA88 in the study. Single-phage values are from Fig. 6 (MOI 10 only). The decrease from the K + DRA88 mixture relative to the single phages was not significant. The MOI-1 time course, including the H325 reduction at 24 h that was absent at 48 h, is reported in Fig. 8 for the mixture and does not describe this single-phage arm. b: K, Alves et al., 2014 – Single-phage arm (Fig. 6) of a study that also tested a K + DRA88 mixture. c: vB\_SauM\_LM12, Melo et al., 2018 – Possible resistant mutants suggested as the cause of regrowth. Attached biomass was not measured for the phage; the "biomass" wording in the abstract refers to the endolysin arm. The abstract reports the phage reduction as less than one order of magnitude, the Results as about one order. Table 1 of the source lists Sa12 under *Staphylococcus haemolyticus*, while its Methods and Results call the same strain *S. aureus*; eligibility criterion (i) depends on which is correct.] d: vB\_SauM-515A1, Abdraimova et al., 2024 – Genome record listed as Draft/Partial. Per-isolate coding was read from the published figure. e: vB\_SauP-436A1, Abdraimova et al., 2024: the study uses 436A and 436A1; confirm 436A1 = MN150710. f: vB\_SauM-A, Kaźmierczak et al., 2022 – Compared with five antibiotics at 100×MIC; phage reduced biomass more than the antibiotics. Deposited record has no CDS features (CDS\_deposited = 0). g: vB\_SauM-C, Kaźmierczak et al., 2022 – Deposited record has no CDS features (CDS\_deposited = 0). h: vB\_SauM-D, Kaźmierczak et al., 2022 – SEM showed more biofilm matrix than the control in some phage-treated samples (e.g. strain 70); the authors describe this as not fully consistent with CV. Deposited record has no CDS features. i: Romulus, Vandersteegen et al., 2013 – The source reports Romulus as 131,333 bp (JX846613) and Remus as 134,643 bp; MW546077.1 is 136,651 bp and matches neither. Remus (60.4% reduction) was tested in the same study but is not in the panel. j: ISP, Verheul et al., 2024 – Attached biomass was not measured. Efficacy improved after mechanical disruption of immature biofilms (−3.3 to −7.2 log) and of mature MSSA biofilms, but not mature MRSA. k: phiIPLA-RODI, Fernández et al., 2021 – In TSB-7 the pH never fell below 5.9 and then rose to approximately 6.2, so the phage was not inactivated. Proposed mechanism: eDNA release and the stringent response (a Newman *rsh* mutant showed lower induction). l: vB\_SaS\_GE1, Grdzelishvili et al., 2025 – Biomass result inconsistent between the text and Fig. 5 of the source study; significance was not inferred from bar heights. Mixed-species and cocktail arms (with phage PNG3) were not extracted. m: vB\_SauM\_VL10, Lerdsittikul et al., 2024 – Phage-resistant mutants SA1-3 and SA4-1 formed less biofilm than wild type (−34.8% and −79%); SA1-2 did not differ. n: RuSa1, Suchithra et al., 2025 – Single strain; viable counts within the biofilm were not extracted. o: vB\_SauP-INT105, Rodríguez-Pinilla et al., 2026 – Deposited record has 26 CDS; the study reports 20 ORFs.

**TABLE II.** General characteristics of the 15 *Staphylococcus aureus* bacteriophage genome records.

| Phage | Accession | Family / Subfamily | Genome size (bp) | GC (%) | CDS (pipeline) | CDS (deposited) | tRNA (deposited) | Record status |
|---|---|---|---|---|---|---|---|---|
| MCE-2014 | KJ888149.1 | *Herelleviridae* / *Twortvirinae* | 141907 | 30.38 | 210 | 204 | 0 | Complete Genome |
| vB_SauM_LM12 | MG721208.1 | *Herelleviridae* / *Twortvirinae* | 143652 | 30.25 | 228 | 227 | 3 | Complete Genome |
| vB_SauM-515A1 | MN047438.1 | *Herelleviridae* / *Twortvirinae* | 148511 | 30.24 | 236 | 236 | 4 | Draft/Partial |
| vB_SauP-436A1 | MN150710.1 | *Rountreeviridae* / *Rakietenvirinae* | 18028 | 29.34 | 22 | 21 | 0 | Complete Genome |
| vB_SauM-A | MN539736.1 | *Herelleviridae* / *Twortvirinae* | 139088 | 30.46 | 192 | 0 | 0 | Complete Genome |
| vB_SauM-C | MN539737.1 | *Herelleviridae* / *Twortvirinae* | 140086 | 30.43 | 192 | 0 | 0 | Complete Genome |
| vB_SauM-D | MN539738.1 | *Herelleviridae* / *Twortvirinae* | 139031 | 30.45 | 192 | 0 | 0 | Complete Genome |
| Romulus | MW546077.1 | *Herelleviridae* / *Twortvirinae* | 136651 | 29.87 | 186 | 185 | 1 | Complete Genome |
| K | NC_005880.2 | *Herelleviridae* / *Twortvirinae* | 148317 | 30.39 | 236 | 233 | 4 | Complete Genome |
| phiIPLA-RODI | NC_028765.1 | *Herelleviridae* / *Twortvirinae* | 142348 | 30.42 | 214 | 213 | 0 | Complete Genome |
| ISP | NC_047720.1 | *Herelleviridae* / *Twortvirinae* | 138339 | 30.42 | 216 | 215 | 4 | Complete Genome |
| vB_SaS_GE1 | OM030343.1 | *Herelleviridae* / *Twortvirinae* | 138106 | 30.4 | 243 | 243 | 4 | Complete Genome |
| vB_SauM_VL10 | OP940114.1 | *Herelleviridae* / *Twortvirinae* | 141746 | 29.86 | 193 | 193 | 0 | Complete Genome |
| RuSa1 | OQ434248.1 | *Herelleviridae* / *Twortvirinae* | 141098 | 30.18 | 248 | 248 | 4 | Complete Genome |
| vB_SauP-INT105 | PZ019817.1 | Unassigned / Unassigned | 17450 | 29.14 | 26 | 26 | 0 | Complete Genome |

Notes: All 15 records are class *Caudoviricetes*. CDS (pipeline): union of deposited and predicted coding sequences after filtering. CDS (deposited): CDS features in the GenBank record (none in vB\_SauM-A, -C and -D). tRNA (deposited): tRNA features in the record; de novo prediction with tRNAscan-SE detected three tRNAs (Asp, Phe, Ile2) in eleven records, one (Ser) in Romulus and none in vB\_SauP-436A1, vB\_SauM\_VL10 and vB\_SauP-INT105. De novo counts may underestimate by one tRNA and the two sources are not interchangeable. Record status is analysis metadata, not an NCBI assertion.

### 3.2 Genome characteristics

Genome sizes ranged from 17,450 to 148,511 bp and GC content from 29.14% to 30.46% (Table II). All 15 records belong to the class *Caudoviricetes*. Thirteen records were assigned to *Herelleviridae*,^(39)^ all of them to the subfamily *Twortvirinae*; one record was assigned to *Rountreeviridae* (*Rakietenvirinae*) and one was unassigned at both ranks. Fourteen records were labelled complete and one was labelled draft or partial. Coding-sequence counts from the pipeline ranged from 22 to 248. The two smallest genomes, vB_SauP-436A1 (18,028 bp, 22 CDS) and vB_SauP-INT105 (17,450 bp, 26 CDS), are an order of magnitude smaller than the remaining 13 (136,651–148,511 bp, 186–248 CDS), and this size difference recurs in every subsequent comparison. Three deposited records, vB_SauM-A, -C and -D, contain no CDS features at all, so their coding sequences and all module calls derive entirely from re-annotation. Transfer RNA features were present in seven deposited records: three in vB_SauM_LM12, one in Romulus and four in each of vB_SauM-515A1, K, ISP, vB_SaS_GE1 and RuSa1. De novo prediction with tRNAscan-SE recovered three tRNAs (Asp, Phe, Ile2) in eleven records, one (Ser) in Romulus and none in vB_SauP-436A1, vB_SauM_VL10 and vB_SauP-INT105, so the deposited and de novo counts are not interchangeable and are reported separately.

### 3.3 Lysis and host-recognition modules

The pipeline selected one endolysin candidate per record and detected a holin candidate in all 15 records (Table III). The domain architecture of the selected endolysin candidates is shown in Figure 1A. Four records carried a full-length LysK-type endolysin of 495 or 496 aa with the CHAP–amidase–SH3b architecture (MCE-2014, vB_SauM_LM12, phiIPLA-RODI and RuSa1). Four further records carried a single-domain or two-domain endolysin: a CHAP–SH3b protein of 250 aa in vB_SauP-436A1 and of 248 aa in vB_SauM_VL10, where the wall-binding domain was resolved as SH3b_P2; a 478-aa protein in vB_SauP-INT105 for which only CHAP was returned; and a 289-aa protein in Romulus carrying a glycoside hydrolase family 73 and lysozyme subfamily 2 assignment and no CHAP, amidase or SH3b entry.

**TABLE III.**
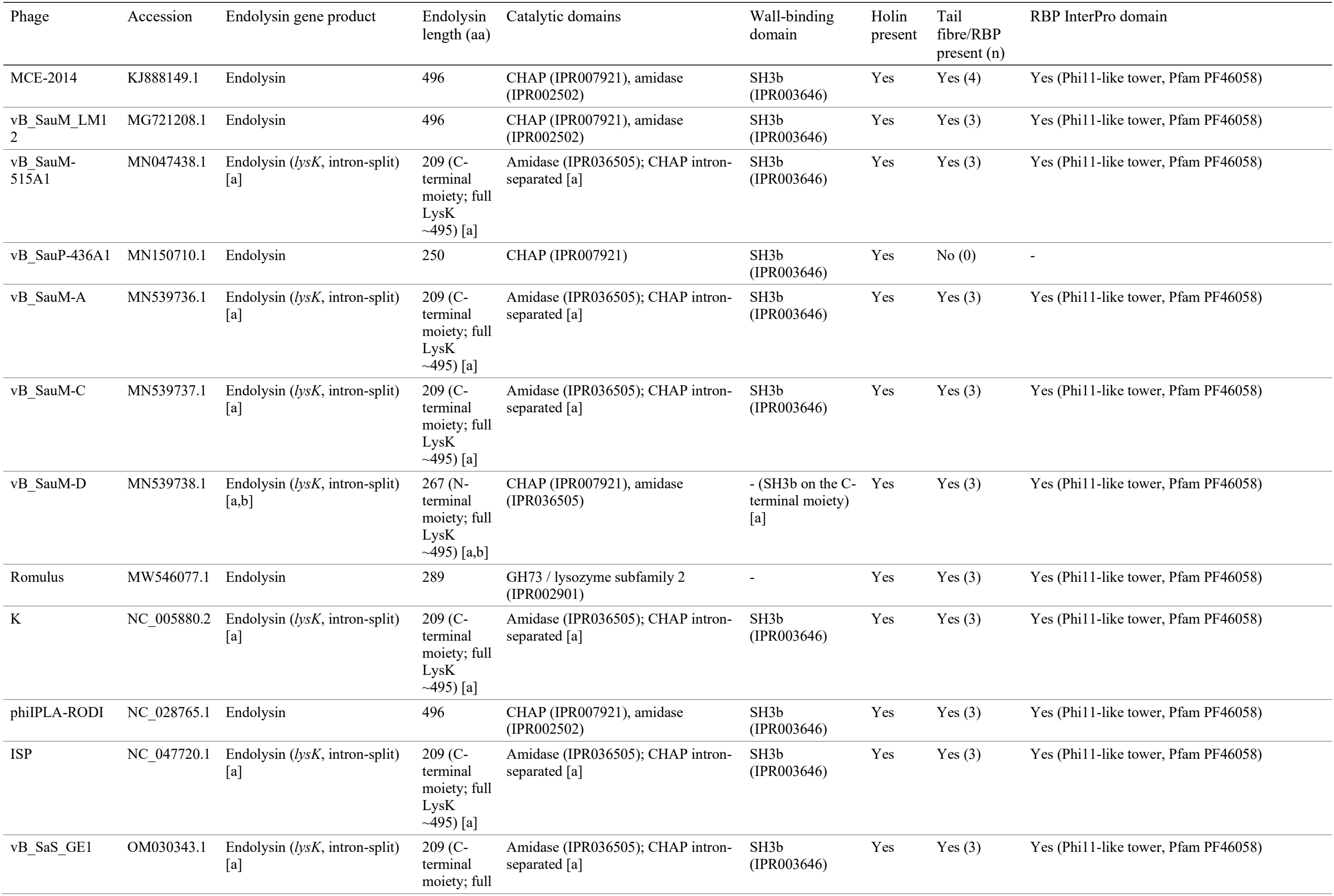
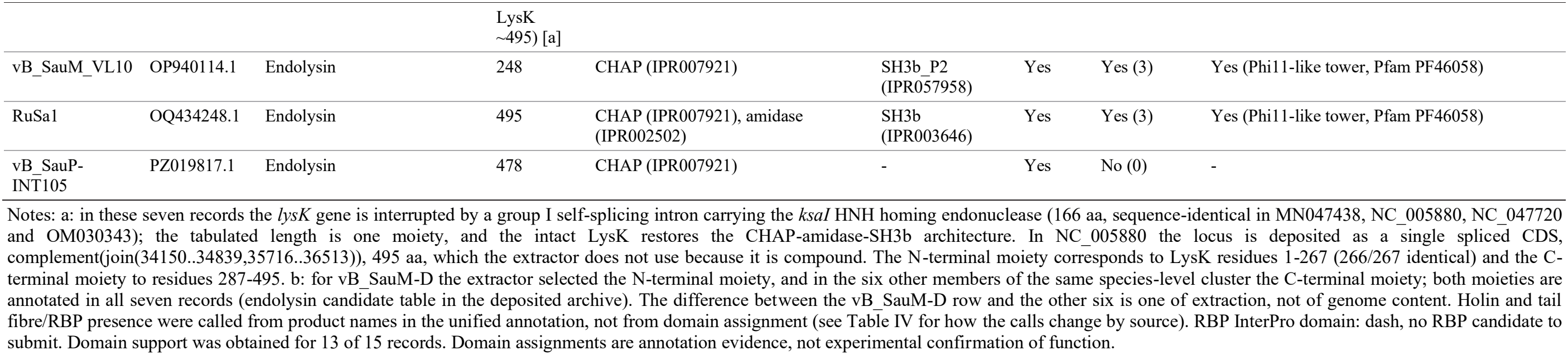
Domain architecture of the lysis module and presence of host-recognition modules among the 15 bacteriophages.

In the remaining seven records the *lysK* locus is interrupted. In phage K the whole locus is deposited as a single spliced coding sequence, complement(join(34150..34839,35716..36513)), 495 aa, which the extractor does not use because it is compound; in vB_SauM-515A1, ISP and vB_SaS_GE1 the same locus is deposited as two separate open reading frames of 267 and 209 aa with a 166-aa HNH homing endonuclease between them, and the endonuclease is sequence-identical in all four records. In vB_SauM-A, -C and -D, whose deposited records contain no CDS features, re-annotation recovers the same three-gene arrangement. The 267-aa moiety corresponds to residues 1–267 of the phage K LysK protein at 266 of 267 identical positions and carries CHAP; the 209-aa moiety corresponds to residues 287– 495 and carries the amidase and SH3b domains. The extractor selected the 209-aa moiety in six of the seven records and the 267-aa moiety in vB_SauM-D, which is why the vB_SauM-D row of Table III shows CHAP where its six near-identical relatives show amidase and SH3b. Both moieties are annotated in all seven records, so this is a difference in which fragment was selected, not in genomic content, and no CHAP domain is reported as absent from any of them.

The pipeline detected 40 putative tail fibre or receptor-binding protein candidates across 13 records; no candidate in that category was detected in vB_SauP-436A1 or vB_SauP-INT105, where none of the 22 and 26 named coding sequences matched the keyword set (reason code below_detection_vocabulary). InterPro assigned a Phi11-like receptor-binding protein C-terminal tower domain (Pfam PF46058) to one protein of 454–458 aa in each of the 13 records with detections (Figure 1B); the assignment was recorded directly for nine of these proteins and reached the other four through a sequence digest identical to a protein analysed directly. For the remaining 27 annotated proteins no RBP-type domain was returned: 26 of them carried only a domain of unknown function, each of the 13 records contributing one protein of 249–302 aa with DUF20551 and one of 118–124 aa with DUF2977, and one 697-aa protein of MCE-2014 carried glycoside hydrolase and collagen-like repeat domains. Holin and RBP calls rest on product names in the unified annotation and, as in the previous study, are lower bounds on annotation completeness rather than measures of biological variability .^(16)^

Drawing both candidate sets to scale separates a module that varies in its parts from one that does not (Figure 1). Across the 15 records the selected endolysin candidates fell into seven domain architectures and ranged from 209 to 496 aa: CHAP–amidase-2–SH3b in four records, the 209-aa amidase-2–SH3b moiety in six, the 267-aa CHAP–amidase-2 moiety in vB_SauM-D, CHAP–SH3b in vB_SauP-436A1, CHAP–SH3b_P2 in vB_SauM_VL10, a single glycoside hydrolase family 73 assignment in Romulus, and CHAP alone in vB_SauP-INT105. Seven architectures are not seven enzyme types. The 209-aa and 267-aa forms are the two moieties of the same intron-split *lysK*, so the apparent difference among the seven records of the largest species cluster reflects which fragment the extractor selected rather than a difference in gene content. The 13 tail fibre or receptor-binding protein candidates shared one architecture: each was 454 to 458 aa, each carried the Phi11-like tower domain, beginning at residue 64 to 66, together with the ORF68 C-terminal domain, ending at residue 452 to 457, and no record carried one of the two domains without the other. The architecture is the same in all 13; the sequences are not. Over the 78 pairs, amino-acid identity ranges from 52.8% to 100.0%, and it divides the set in the same place as the whole-genome comparison and the phylogeny. Among the eleven candidates of 458 aa identity is 91.3 to 100.0%, with five pairs identical: ISP and K, vB_SauM-515A1 and vB_SaS_GE1, and vB_SauM-A, -C and -D to one another. The two candidates of 454 aa, from Romulus and vB_SauM_VL10, are 87.2% identical to each other over 396 of 454 aligned positions and 52.8 to 55.2% identical to the eleven. Restricting the count to the domains gives the same picture and not a narrower one: 52.4 to 100.0% within the tower domain and 54.4 to 100.0% within the ORF68 C-terminal domain, so the divergence between the two groups is not confined to the regions outside the annotated domains. All 58 domain assignments drawn in the figure are profile matches; no InterPro-N neural prediction was drawn, so every box rests on a signature model rather than on a probability score. A shared domain architecture therefore describes the module at the level of its parts and not the binding specificity those parts carry, which differs between the two groups at nearly half of all aligned residues and which these data cannot resolve further.

### 3.4 Detection across annotation sources

Processing the three product-name sources separately through the same detection funnel changed what was detected without changing the genomes (Table IV). A holin keyword was matched in 10 of 15 records using the deposited annotation and in 15 of 15 using either Pharokka or Phold; an RBP keyword was matched in 10 of 15, 13 of 15 and 13 of 15 records respectively. At the locus level the three sources returned 18, 39 and 40 RBP loci. The union across the three sources was 15 of 15 for holin and 15 of 15 for RBP, and no record was negative in all three. Three records, vB_SauM-A, -C and -D, return no value at all for the deposited arm because that record calls no coding sequence, which the pipeline reports as absent_in_annotation_source rather than as an absence of the gene. Two records moved in the opposite direction: vB_SauP-436A1 and vB_SauP-INT105 are RBP-positive in the deposited annotation and negative after re-annotation, because re-annotation replaced the deposited product names that had matched the keyword set. The previous study recorded the same behaviour for vB_SauP-436A1, where detection of tail fibre or RBP genes rose from 14 to 20 of 22 genomes after re-annotation and to all 22 when the sources were pooled .^(16)^ Endolysin selection was not affected: the same candidate was selected in every arm, so it is not repeated in Table IV. These differences describe annotation provenance and must not be read as variation in gene content.

**TABLE IV.** Detection of holin and receptor-binding protein (RBP) across three annotation sources in the 15 bacteriophage genome records.

| Phage | Accession | Size (kb) | Holin GB/Phk/Phd | RBP GB/Phk/Phd | RBP loci GB/Phk/Phd |
|---|---|---|---|---|---|
| MCE-2014 | KJ888149.1 | 141.9 | Yes/Yes/Yes | Yes/Yes/Yes | 1 / 3 / 4 |
| vB_SauM_LM12 | MG721208.1 | 143.7 | Yes/Yes/Yes | Yes/Yes/Yes | 1 / 3 / 3 |
| vB_SauM-515A1 | MN047438.1 | 148.5 | Yes/Yes/Yes | Yes/Yes/Yes | 2 / 3 / 3 |
| vB_SauP-436A1 | MN150710.1 | 18.0 | No/Yes/Yes | Yes/No/No | 2 / 0 / 0 |
| vB_SauM-A | MN539736.1 | 139.1 | NA/Yes/Yes | NA/Yes/Yes | NA / 3 / 3 |
| vB_SauM-C | MN539737.1 | 140.1 | NA/Yes/Yes | NA/Yes/Yes | NA / 3 / 3 |
| vB_SauM-D | MN539738.1 | 139.0 | NA/Yes/Yes | NA/Yes/Yes | NA / 3 / 3 |
| Romulus | MW546077.1 | 136.7 | Yes/Yes/Yes | Yes/Yes/Yes | 1 / 3 / 3 |
| K | NC_005880.2 | 148.3 | Yes/Yes/Yes | Yes/Yes/Yes | 3 / 3 / 3 |
| phiIPLA-RODI | NC_028765.1 | 142.3 | Yes/Yes/Yes | Yes/Yes/Yes | 3 / 3 / 3 |
| ISP | NC_047720.1 | 138.3 | No/Yes/Yes | No/Yes/Yes | 0 / 3 / 3 |
| vB_SaS_GE1 | OM030343.1 | 138.1 | Yes/Yes/Yes | No/Yes/Yes | 0 / 3 / 3 |
| vB_SauM_VL10 | OP940114.1 | 141.7 | Yes/Yes/Yes | Yes/Yes/Yes | 1 / 3 / 3 |
| RuSa1 | OQ434248.1 | 141.1 | Yes/Yes/Yes | Yes/Yes/Yes | 2 / 3 / 3 |
| vB_SauP-INT105 | PZ019817.1 | 17.4 | Yes/Yes/Yes | Yes/No/No | 2 / 0 / 0 |
| Total |  |  | 10/15, 15/15, 15/15 | 10/15, 13/15, 13/15 | 18 / 39 / 40 |

Notes: GB: annotation as deposited in GenBank; Phk: Pharokka v1.10.1; Phd: Phold v1.3.0. All three arms were processed through the identical detection funnel; only the source of CDS product names differed. NA: the deposited record called no CDS (vB\_SauM-A, -C, -D), so there was nothing to scan (reason code absent\_in\_annotation\_source). Union across the three sources: holin 15/15, RBP 15/15; no record was negative in all three. Every negative carries a reason code and none is reported as genuinely absent. Phynteny resolved residual hypothetical proteins and was not used to make module calls. Endolysin detection was identical in all three arms and is therefore not repeated here (Table III).

### 3.5 Whole-genome relatedness

The VIRIDIC heatmap showed substantial variation in pairwise intergenomic similarity across the 15 records (Figure 2). The highest displayed off-diagonal value was 99.9%, between vB_SauM-A and vB_SauM-D. The records used for 436A1 and INT105 shared 87.1% intergenomic similarity with each other, whereas each shared less than 1% with the other 13 records. These values describe relatedness among the analysed records and were not used to infer biofilm activity. No pair reached 100.0% similarity. As in the previous study, records were not dereplicated at the species level,^(16)^ and 21 of the 105 record pairs reached or exceeded the 95% species-level threshold. At the default VIRIDIC thresholds (95% for species, 70% for genus), the 15 records formed nine species-level clusters and three genus-level clusters. Seven records (K, vB_SauM-A, vB_SauM-C, vB_SauM-D, vB_SauM-515A1, ISP and vB_SaS_GE1) shared one species-level cluster; eleven records, including these seven, formed the first genus-level cluster; 436A1 and INT105 formed a second; and Romulus and vB_SauM_VL10 (78.7% similarity) formed a third. Romulus and vB_SauM_VL10 shared 39.8– 43.3% similarity with the eleven records of the first cluster. These clusters describe sequence relatedness and were not used to assign taxonomy.

### 3.6 TerL-based phylogeny

The TerL phylogeny included 13 of the 15 analysed genome records (Figure 3); no TerL sequence was extracted for MN150710.1 and PZ019817.1. The extracted sequences differed in length: eight were 605 aa, MCE-2014 and phiIPLA-RODI 486 aa, vB_SauM-515A1 515 aa, Romulus 373 aa and vB_SauM_VL10 217 aa.

Over their aligned positions, ten sequences were identical, and RuSa1 differed from them by 0.2% (99.8% identity). Romulus and vB_SauM_VL10 shared 88.8% identity with each other (178 aligned residues) and about 71% and 75%, respectively, with the ten identical sequences. The alignment had 485 constant sites (79.8%) and 31 parsimony-informative sites. The tree separated the Romulus–vB_SauM_VL10 pair from the other 11 records by a branch of 0.291 substitutions per site with ultrafast bootstrap support of 100% (SH-aLRT 100%); the terminal branches were 0.101 (Romulus) and 0.033 (vB_SauM_VL10). Within the group of 11, all internal branches had zero length or nearly so, and the bootstrap values on them (40–53%) are therefore not informative about branching order, which is not resolved. The VIRIDIC comparison independently supports the separation of Romulus and vB_SauM_VL10 from the other records (Section 3.5). Because the Romulus and vB_SauM_VL10 sequences are partial relative to the 605-aa sequences and the tree has no outgroup, their branch lengths and the position of the root should be interpreted cautiously. The analysis describes relationships inferred from a single marker for the included records and does not replace the whole-genome comparison in Figure 2.

## DISCUSSION

Published biofilm responses were not directly comparable across all records because studies differed in bacterial isolates, biofilm stage, exposure conditions, controls and outcome measures. Attached biomass and viable counts also described different aspects of the response. For example, Table I records a significant reduction in viable counts after INT105 exposure in two isolates, but a statistically significant reduction in attached biomass in only one. Genomic similarity and annotation-based candidate detection were therefore interpreted independently of biofilm efficacy. Record metadata, differences in annotation provenance and incomplete coverage of the TerL analysis limited interpretation. The study did not establish a genomic predictor of biofilm response. Several records were highly similar at the genome level, so their reported outcomes are not independent observations of genomic variation: vB_SauM-515A1, K, ISP, vB_SaS_GE1 and vB_SauM-A, -C and -D shared one species-level VIRIDIC cluster, yet Table I lists an isolate-dependent increase for vB_SauM-515A1, decreases for K, ISP and vB_SauM-A, -C and -D, and an unclear biomass outcome for vB_SaS_GE1, obtained in different isolates and assays. These differences cannot be attributed to genomic similarity or dissimilarity. The TerL analysis was further limited by partial sequences for some records and by near-identical sequences within the larger group. Detection counts for holin and tail fibre or RBP genes are lower bounds on annotation completeness; domain support for the RBP candidates was obtained by InterPro, whereas holin detection rests on product names alone. Table IV shows how far these counts depend on the annotation source, and the endolysin rows of Table III show that the fragment an extractor selects can look like a domain difference between otherwise near-identical genomes. No enzymatic measurement was made: where this manuscript reports an intact domain architecture it reports genomic capacity and not catalytic equivalence to a canonical enzyme, and neither the activity of the spliced LysK product in the seven intron-interrupted records nor the efficiency of that splicing in vivo was measured here.

The comparative analysis described genome characteristics, annotation-based candidate detection, domain architecture and whole-genome relatedness across 15 literature-linked *S. aureus* phage records. An endolysin and a holin candidate were detected in every record and a tail fibre or receptor-binding protein candidate in 13 of them; the receptor-binding candidates shared a single two-domain architecture, whereas the endolysin candidates fell into seven, in part because an intron-split *lysK* is represented in the annotation by two separate moieties. Running the same detection funnel over three product-name sources changed the holin and receptor-binding protein counts without changing the genomes, so those counts describe annotation provenance and are lower bounds on annotation completeness. A TerL phylogeny provided a separate marker-based comparison for 13 records and resolved a single split. Published biofilm outcomes varied by isolate, condition and outcome measure and should be interpreted at that level. Neither genomic similarity nor annotation-based detection established the direction of a biofilm response.

## ACKNOWLEDGEMENTS

The authors thank the Department of Biology, Faculty of Science and Technology, Universitas Terbuka, and the Master’s Program in Biotechnology, Graduate Faculty, Universitas Jember.

## CONFLICT OF INTEREST

The authors declare no conflict of interest.

## AUTHORS’ CONTRIBUTION

IAF - Data curation, Formal analysis, Investigation, Visualization, Writing – original draft; IAH - Conceptualization, Methodology, Software, Supervision, Validation, Writing – review & editing. Both authors read and approved the final manuscript. During the preparation of this work, the authors used Claude (Opus 5.0; Anthropic) to assist with developing the analysis scripts, suggesting candidate articles (Section 2.2), English-language editing, and with reviewing and structuring the manuscript. After using this tool, the authors reviewed and edited the content as needed and take full responsibility for the content of the publication.

## DATA AVAILABILITY

The versioned genome accessions used for analysis are listed in Table II. The software release used to generate the reported results (pipeline version V.5.2, stages S1–S7, engine commit 5635ec0, run on 6 December 2026 and repeated on 7 December 2026, from which the reported values are taken), together with the genome records used as input, the annotation output of each source, the iTOL annotation files and the domain coordinate table, is archived on Zenodo as “Phage Characterization Toolkit v5.2” (https://doi.org/10.5281/zenodo.25172487). The same code and data are also available in the public repository at https://github.com/HivanA98/Comparative-Genomic-Characterisation-of-S.aureus-Bacteriophages-with-Reported-Biofilm-Outcomes. The release used in the previous study is archived as “Phage Characterization Toolkit v3.2 — *Staphylococcus aureus* release: supplementary code and data for ‘In silico characterization of lysis and host-recognition modules in *Staphylococcus aureus* bacteriophage genomes’”, version v3.2.3-MIOC-revision.^(19)^

## Notes

**Financial support:** This research received no specific grant from any funding agency in the public, commercial, or not-for-profit sectors.

https://github.com/HivanA98/Comparative-Genomic-Characterisation-of-S.aureus-Bacteriophages-with-Reported-Biofilm-Outcomes

### Competing Interest Statement

The authors have declared no competing interest.

### Summary of Updates

changing the link of github and adding Zenodo link at DATA AVAILABILITY

